# Hopfield networks trained with natural images express orientation selectivity

**DOI:** 10.64898/2026.11.30.769897

**Authors:** Michael Helde, Arash Afraz

## Abstract

Orientation selectivity in the primary visual cortex is usually framed as a feedforward computation, although V1 contains dense recurrent circuitry capable of storing and transforming population activity. We ask whether orientation selectivity emerges in unsupervised recurrent networks trained only on natural images. We studied two related models, both using a Hopfield network to model a V1 columnar pinwheel structure. The two models include a single-receptive-field Hopfield network and a tiled V1 network containing many local populations with explicit within- and cross-receptive-field connectivity. Both models replicate orientation selectivity levels observed in neurophysiology after Hebbian learning. We find that natural image activity contains orientation specific structure that recurrent circuitry can amplify or erase. This orientation specific structure can be learned and mirrored simply by unsupervised Hebbian learning on natural images.

## Introduction

Orientation selectivity is a central example of neural computation in the early visual system. In the classical feedforward account, elongated arrangements of thalamic inputs create an initial orientation bias in V1 simple cells. Hubel and Wiesel’s classical recordings in cat striate cortex showed that cortical neurons respond selectively to oriented edges and distinguished simple from complex receptive-field organizations (Hubel and Wiesel 1962). Intracortical excitation, inhibition, and normalization then stabilize or sharpen that bias across changes in contrast and visual context. Physiological evidence supports a major thalamic contribution, but it also shows that the final cortical response cannot be understood from feedforward convergence alone (Ferster and Miller 2000).

The temporal structure of V1 responses makes this distinction especially important. Orientation tuning evolves during the response rather than appearing as a single static filter output. Reverse correlation measurements in macaque V1 showed that preferred and nonpreferred orientations can contribute at different response latencies, indicating that recurrent excitation and inhibition reshape tuning after the initial drive arrives (Ringach Hawken and Shapley 1997). Horizontal anatomy provides a circuit substrate for this contextual computation. In tree shrew V1, long range axons preferentially connect sites with similar orientation preference whose receptive fields lie along the same visual axis. Local connections are less specific, whereas longer range projections are biased toward cooriented and coaxially aligned targets (Bosking et al. 1997). This organization is well suited to linking separated pieces of a contour, but its developmental and computational origin remains unresolved.

Several earlier approaches motivate this model. Softky and Kammen (1989) showed that Hebbian learning could shape receptive field geometry from the statistics of visual experience, while Olshausen and Field (1996) demonstrated that sparse coding of natural images produces localized oriented filters without orientation labels. Cadena et al. (2019) showed that nonlinear deep models predict V1 responses to natural images better than static filter banks. Left unaccounted for by these studies is a recurrent, experience dependent model which assesses whether orientation selective activity and horizontal structure can emerge through local Hebbian plasticity rather than error backpropagation.

Here we test whether natural image driven Hebbian association can produce both orientation selective activity and orientation specific horizontal structure in a Hopfield model (Hopfield 1982). The models deliberately separate local feature encoding from recurrent interactions. A single receptive field network asks whether natural image patches can support oriented responses and associative reconstruction. A tiled network asks how recurrence within a retinotopic population differs from recurrence between neighboring populations. We then test whether activity dependent pruning converts natural image covariance into Bosking-like horizontal connectivity.

## Results

The single receptive field network learned from small circular patches sampled from the Olshausen and Field natural image collection. After training, a separate bank of oriented gratings measured each unit’s tuning. The gratings were diagnostic probes and never entered learning. The model produced a broad distribution of orientation selectivity, but the distribution changed strongly with center surround preprocessing, nonlinear gain, blank referencing, and whether responses were measured before or after recurrent settling. Orientation selectivity in this model is therefore a network operating point, not a fixed property of the random encoder alone.

A held out natural patch provides a visual example of the learned representation. The selected patch came from one of 100,000 unique locations in scenes that were excluded from training. Its decoded output shows a higher Fourier orientation index. The example shows orientation regularization since the output is smoother and more oriented but lower in contrast than the original patch.

To understand how recurrent topology shaped these responses, we proposed a tiled model that separated recurrent connections within one receptive field population from connections between different populations. Four limiting networks isolated no recurrence, within field recurrence, cross field recurrence, and both connection classes. The final population distributions differed even though all networks received the same feedforward drive. Cross field connections shifted the population toward lower global orientation selectivity after settling, and increasing cross field density reduced the fraction of cells above the prespecified selectivity threshold across independent wiring masks.

The recurrent trajectories explain why the final distributions cannot be interpreted from a single update. Cross field and all to all networks progressively moved away from their feedforward states. Their trajectories were nearly identical because a large tiled network offers far more possible partners outside a local receptive field than inside it. Within field recurrence followed a distinct and faster trajectory. These results support a dynamical interpretation: horizontal recurrence redistributes population activity, and dense cross field coupling can average away local orientation differences as the network approaches its long term state.

To determine whether natural-scene statistics could support orientation-specific horizontal connectivity, neighboring receptive-field populations were trained on native-resolution images using a covariance-based Hebbian update. Responses to held-out scenes showed a small but reproducible elevation in coactivity among similarly tuned neuronal pairs whose preferred orientations were aligned with the axis separating their receptive fields. This relationship replicated across independently initialized networks, indicating that it arose from statistical regularities in the visual input rather than from a particular random connectivity pattern.

Evidence for corresponding structural reorganization was limited. Crossfield connectivity was initialized as a random subset of eligible synapses and progressively reduced from 10% to 7%. The surviving connections exhibited little enrichment for orientation similarity but displayed statistically significant collinear receptive-field geometry (Fig 3D). Because the implemented rule could eliminate existing synapses but could not establish new ones, its outcome was constrained by the initial random graph and by its reliance on synaptic magnitude for pruning. Thus, natural-image covariance provided an orientation-dependent activity signal, but the current plasticity mechanism was insufficient to transform that signal into the orientation-specific horizontal architecture reported by Bosking and colleagues.

To test whether the selectivity effects required higher-order natural-image structure, we trained separate networks on three matched input ensembles: intact natural scenes, amplitude-matched phase-scrambled scenes, and mean- and variance-matched white noise. These were training controls, not test-only perturbations: each network learned its encoder and recurrent weights from its assigned ensemble before all weights were frozen for the common orientation assay. The comparison used five paired encoder and wiring seeds, 16 RF populations, 48 units per RF, a = 0.07, and c = 0, while receptive-field diameter d was varied in source-image pixels.

Settled orientation selectivity generally decreased as receptive-field diameter increased in all three training ensembles (Figure 4B,D). In the natural-image condition, mean settled gOSI decreased from 0.131 ± 0.026 at d = 6 pixels to 0.105 ± 0.016 at d = 96 pixels. Over the same range, the fraction of units with gOSI greater than 0.2 decreased from 17.9 ± 10.7% to 8.8 ± 4.7%. Phase-scrambled and white-noise training showed comparable diameter dependence. Recurrence usually increased mean gOSI relative to the step-0 response, particularly at intermediate and large diameters, but this increment was not specific to natural images (Figure 4C).

Natural training did not yield a consistent advantage over phase-scrambled training. For the normalized log-diameter area under the curve, the paired natural-minus-phase-scrambled difference in settled gOSI was −0.0007 ± 0.0076 across seeds, with mixed signs across the five paired networks (exact two-sided sign-flip P = 0.875). The corresponding difference in the fraction above the 0.2 threshold was −0.39 ± 3.02 percentage points (P = 0.750). Thus, the controls do not support a selective contribution of higher-order natural phase relationships to the measured orientation selectivity. Instead, the common decline across natural, phase-scrambled, and white-noise training indicates that RF aperture scale, network architecture, preprocessing, and the orientation assay itself are substantial determinants of the response.

Natural-image training is sufficient to produce orientation-selective activity in the recurrent networks, and held-out natural scenes contain a small, reproducible collinearity-dependent covariance signal. However, the phase-scrambled and white-noise controls show that higher-order natural-image structure is not necessary for the measured gOSI effect in the present architecture. Recurrent topology and RF aperture scale strongly govern the final population distribution, while the current pruning rule does not reliably convert the weak activity covariance into Bosking-like orientation-specific horizontal wiring. The results therefore support a model in which recurrent architecture regulates the expression and temporal evolution of orientation selectivity, but they do not yet establish natural-image statistics as its unique cause.

## Methods

We studied two related recurrent networks. The single field model represented one circular V1 receptive field with a large neural population and maximum initial connectivity. The tiled model arranged many circular receptive field populations on a hexagonal retinotopic lattice. Both models learned from grayscale natural images without class labels or backpropagation. The single field network used the Olshausen and Field image stack. The tiled topology experiments used grayscale object and natural scene images.

For local visual encoding, images were robustly intensity normalized. A center surround filter emphasized local luminance transitions before each circular patch entered the neural population. In the single field model, pixels were projected through a fixed dense random filter bank and a logistic response nonlinearity. In the tiled model, every receptive field used the same local filter bank learned by correlation based Hebbian updates. These filters provided local visual drive; they were not explicit orientation channels.

For recurrent learning, the single field network stored natural image activity patterns with either a projection memory or a covariance Hebbian memory. Recurrent updates were damped so that neural states moved gradually toward stored population patterns. A ridge regularized linear readout reconstructed grayscale pixels for recall and visualization only (Figure 1). It was not used to estimate orientation tuning.

**Figure 1.**
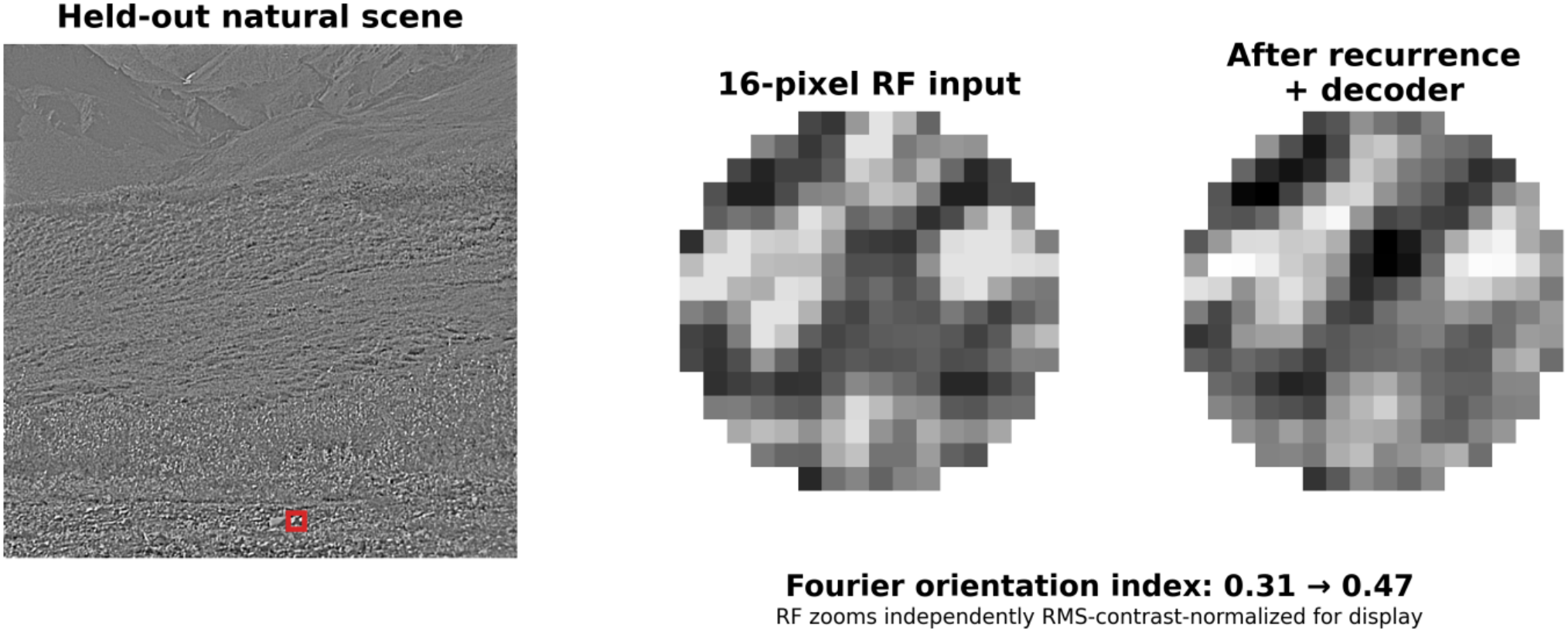
A held out natural image patch becomes more orientation concentrated after encoding recurrent settling and decoding. The red square marks the sampled 16 pixel receptive field. Fourier orientation concentration increased from 0.31 in the input to 0.43 after feedforward encoding and decoding and to 0.47 after recurrent settling. The two patch enlargements are independently contrast normalized for display. The decoded patch retained 35 percent of the input contrast so the result should be interpreted as regularization or denoising rather than edge contrast enhancement.

**Figure 2.**
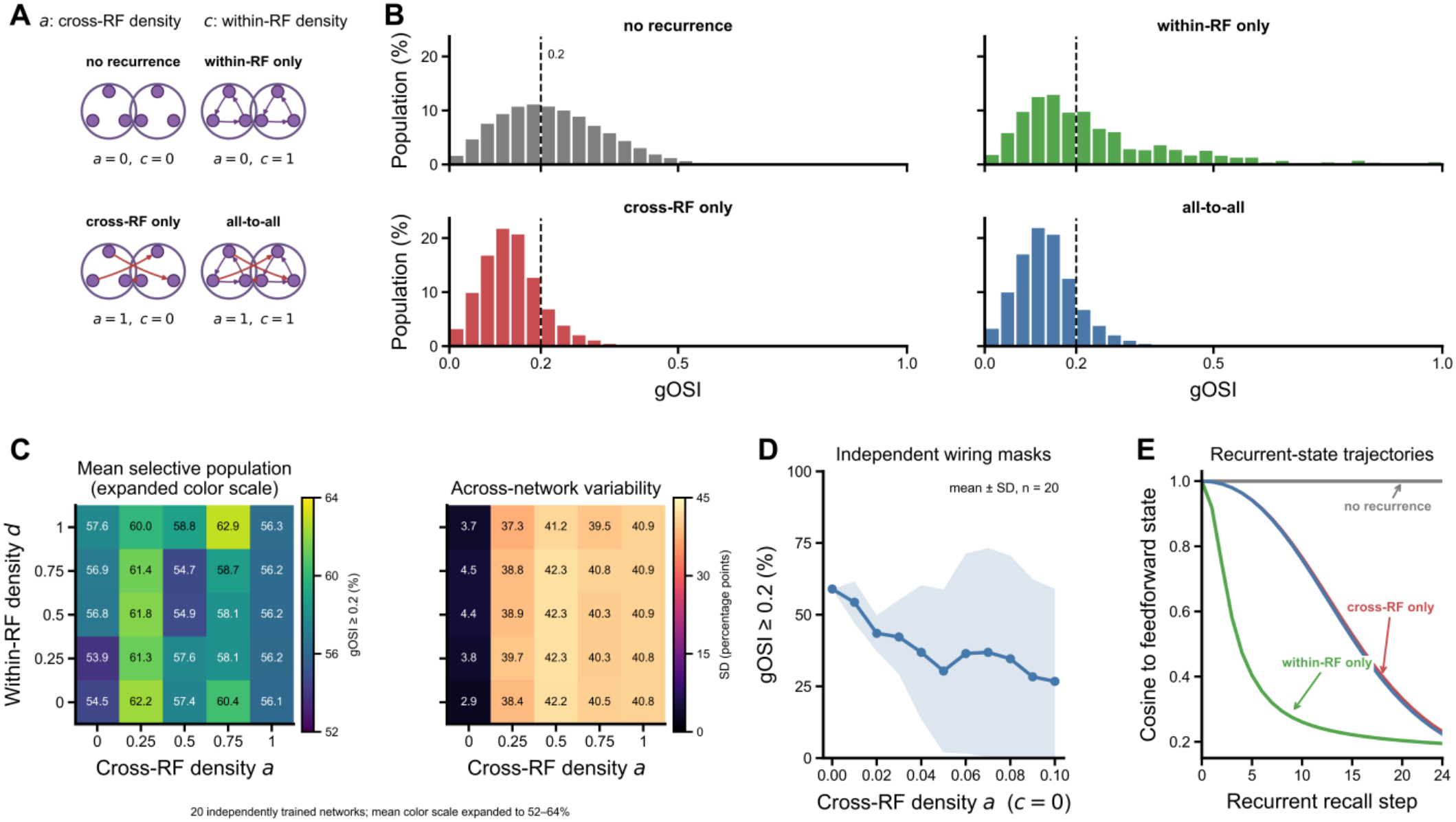
Recurrent topology reshapes orientation selectivity and network state. A shows the four limiting connectivity regimes. B compares the final global orientation selectivity distributions. C maps the selective fraction across within field and cross field density. D shows the mean and variability across 20 independently sampled cross field wiring masks. E follows the recurrent state relative to its initial feedforward representation. Cross receptive field connectivity has the largest influence because it dominates the available recurrent degree in the tiled network.

**Figure 3.**
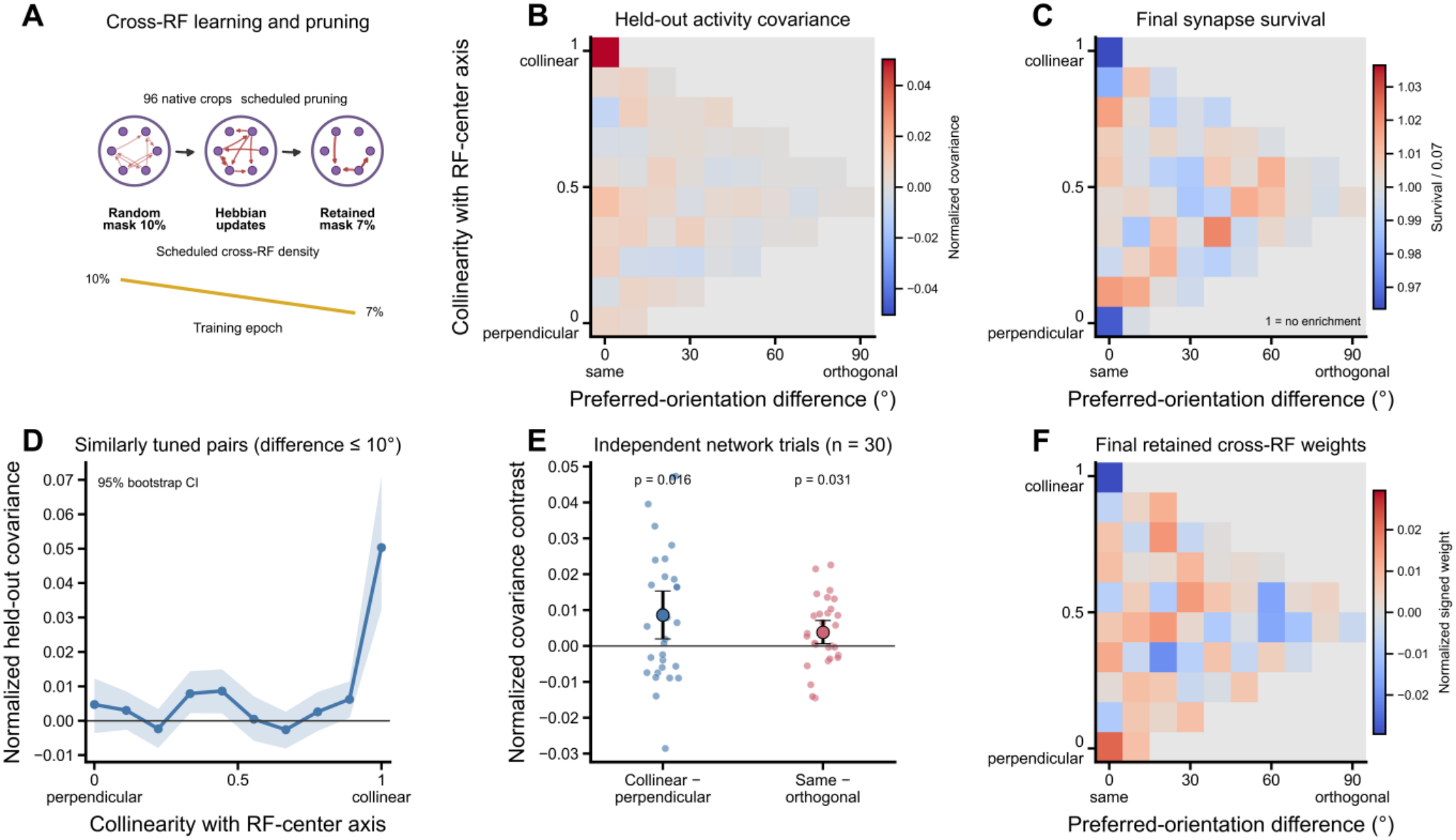
Natural image activity contains a small collinearity dependent covariance signal, but selective synapse preservation remains weak. A summarizes Hebbian learning and scheduled pruning. B shows held out cross field covariance as a function of orientation difference and alignment with the receptive field axis. C shows synapse survival relative to the global pruning rate. D and E summarize the replicated covariance contrasts across 30 independently trained networks. F shows final retained cross field weights. The activity effect is reliable, but the final graph does not show strong orientation specific enrichment.

**Figure 4.**
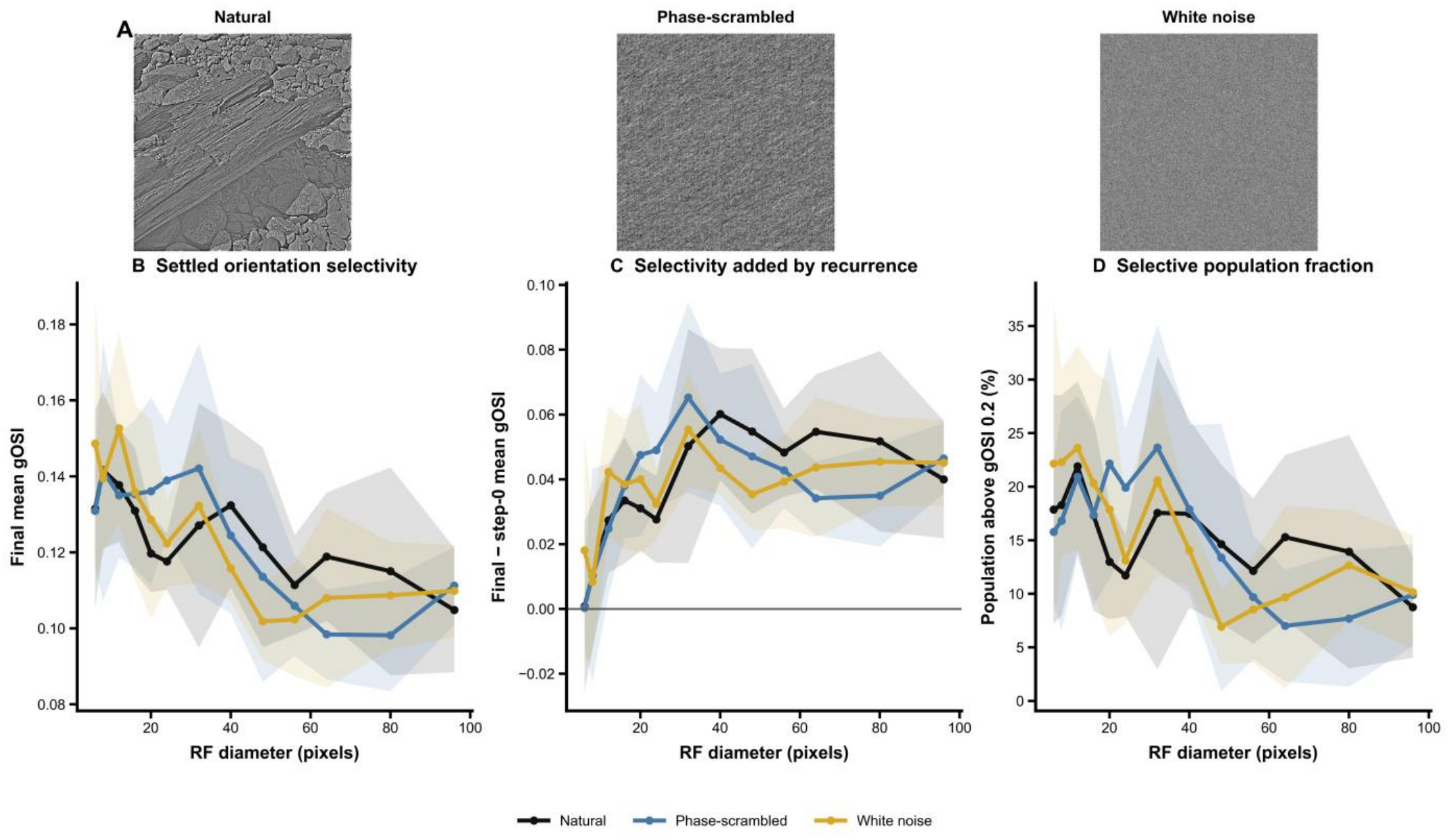
Natural-image controls do not reveal a higher-order natural-statistics advantage. (A) Representative natural, amplitude-matched phase-scrambled, and mean/variance-matched white-noise inputs. (B) Settled population mean gOSI after cross-RF recurrent dynamics. (C) Recurrence-added selectivity, defined as settled minus step-0 mean gOSI. (D) Percentage of units with settled gOSI greater than 0.2. Curves show means across five paired wiring and encoder seeds; shading indicates ±1 SD. All panels use 16 RF populations, 48 units per RF, cross-RF density a = 0.07, within-RF density c = 0, intact RF correspondence, and the fixed source-pixel-frequency assay.

Covariance-Hebbian recurrence mean centered the encoded training states.

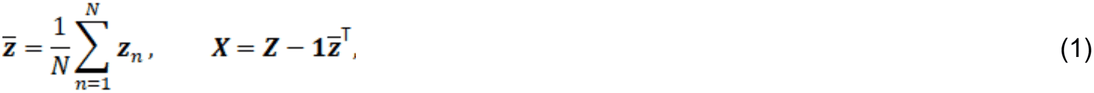

The zero-diagonal covariance memory was

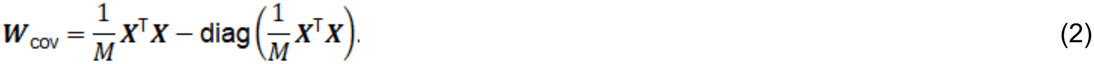

The same damped update was then applied with this map replacing the projection operator.

The tiled network separated within receptive field density from cross receptive field density. Recurrent weights reflected centered coactivity across the natural image training set and were normalized for each neuron’s enabled degree. The four limiting conditions switched the two connection classes on or off. Density sweeps sampled intermediate proportions of available synapses. The structural learning experiment restricted cross field connections to neighboring receptive fields, applied covariance Hebbian updates, and pruned the weakest existing weights along a fixed 10 percent to 7 percent schedule.

The tiled recurrent memory used centered, RMS-normalized population patterns. Its unmasked Hebbian sum was

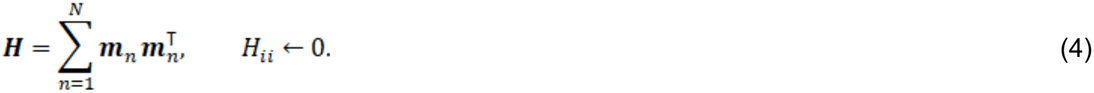

To assay orientation selectivity, all weights were frozen before testing. Eighteen gratings spanning 0 through 170 degrees were presented at a fixed phase and spatial scale. Population orientation selectivity was summarized with global orientation selectivity index, the normalized vector strength of each neuron’s response across doubled orientation angles. Tiled network responses were measured relative to a blank image, and 0.2 was used as a prespecified descriptive threshold. Fourier orientation concentration was used separately to describe the spatial structure of receptive field estimates and reconstructed patches.

Global orientation selectivity was defined by doubled-angle vector strength.

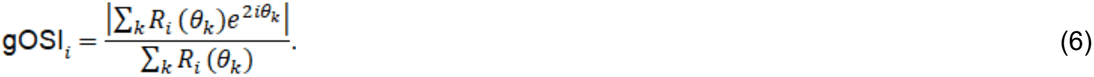

The secondary preferred-versus-orthogonal index was

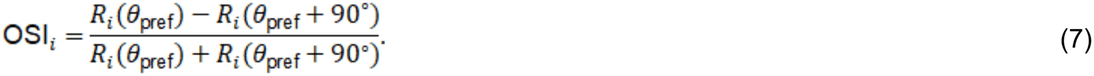

The doubled angle makes gOSI periodic over 180 degrees rather than 360 degrees.

Orientation-specific connectivity was analyzed using the axial orientation difference

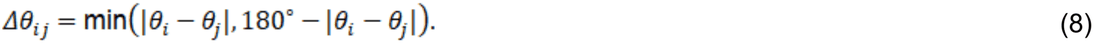

Connection survival enrichment was

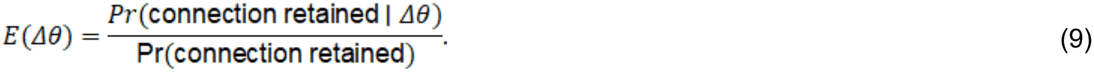

For neighboring receptive fields f and g joined along axis φfg, mean collinearity mismatch was

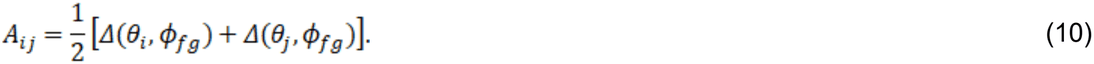

Orientation-label permutations supplied null distributions for signed parallel-minus-orthogonal weight effects.

To assess replication, connectivity sweeps were repeated across independently sampled wiring masks where indicated. The pruning analysis used 30 independently initialized networks with new train and test scene splits, encoders, masks, weights, and presentation orders. Covariance was evaluated only on held out scenes. Confidence intervals were obtained by resampling network trials, and sign flip tests evaluated whether the collinear and same orientation contrasts differed from zero. Complete configurations and saved outputs remain in the accompanying code.

## Discussion

Natural image training produced orientation selective activity in both a single receptive field network and a tiled model, with the strongest selectivity occurring at low connectivity. No orientation labels were supplied, and the gratings used to measure tuning were never presented during learning. These findings show that natural images contain sufficient orientation structure for selectivity to emerge in an unsupervised recurrent circuit. This result is consistent with Olshausen and Field (1996), who found that localized oriented receptive fields emerge from sparse coding of natural images. Our model differs because learning was governed by Hebbian association within a built in circuit architecture rather than by optimization of a loss function. In sparse coding and related optimality accounts, the loss function can be interpreted as a proxy for evolutionary pressure, whereas the present model does not attempt to explain circuit evolution.

Orientation selectivity was not a fixed property of an individual unit but depended strongly on the surrounding network. In the tiled model, connections between receptive fields had the greatest effect on population activity and progressively reduced selectivity as the network approached convergence. Dense cross field coupling occupied much of the recurrent degree available to each unit and averaged away local differences in orientation preference, leaving fewer units above the orientation selectivity threshold of 0.2. Orientation tuning is therefore most informative as a local description of responses within a restricted population. In a large interconnected network, activity also reflects contextual input from units outside the classical receptive field. The model further distinguishes transient amplification from the final attractor, since early recurrent states can appear more selective even when prolonged settling produces a less differentiated population. This offers a computational link to the temporal evolution of orientation tuning observed in macaque V1 by Ringach, Hawken, and Shapley (1997) and suggests that biological comparisons should use matched response windows rather than treating the final fixed point as the only relevant state.

The distinction between receptive field structure and response selectivity is also important. A unit can obtain a high global orientation selectivity index through nonlinear saturation or blank referencing even when its estimated receptive field is not a clean Gabor like feature. Conversely, sparse coding can produce sharply oriented dictionary elements without maximizing the proportion of units that exceed a particular response threshold. Receptive field anatomy, orientation tuning, visual drive, and reconstruction quality should therefore be evaluated separately. This distinction also clarifies the contribution of Hebbian learning. Deep networks trained by error backpropagation can predict V1 responses well, but selectivity in such models may be built into the architecture or tuned through the error signal. The present simulations support the narrower conclusion that natural image statistics can generate selective activity without labels or error backpropagation and that recurrence can substantially alter this selectivity after the initial feedforward response. This is consistent with thalamic input establishing an orientation bias while intracortical circuits regulate its timing, gain, and contextual expression.

Held out natural scenes also contained a weak but reproducible relationship between preferred orientation and visual field axis, resembling the collinearity reported by Bosking and colleagues. Hebbian pruning did not preserve this signal in the surviving synapses, likely because fixed random connectivity and one way pruning prevented the graph from reorganizing around the detected statistical structure. Several model simplifications restrict biological compatibility. The recurrent weights in the all-to-all connectivity model are symmetric rather than directed, the unit dynamics do not reproduce spikes or conductance, and receptive field diameter is not calibrated in visual degrees. Future work should use a common high-resolution scene set across models, small receptive fields relative to the image, consistent blank referenced response measures, and direct comparisons with the temporal dynamics of V1 population recordings.

